# Distilling articulatory EMG for EEG-only recognition of spoken and silently articulated words

**DOI:** 10.64898/2026.12.21.775780

**Authors:** Beichen Hu, Haonian Zhao, Jianhao Sun, Pengxiang Dong, Ran Wang

## Abstract

Can muscle activity improve word recognition from electroencephalography (EEG) alone? An EEG student learned to reconstruct masked signals and match the representations of a teacher trained on surface electromyography (EMG) from the articulatory muscles. Calibration and inference used only EEG. In five-fold within-speaker tests on ten Mandarin words from 30 speakers, balanced accuracy averaged 59.05% for overt speech and 44.63% for silent articulation across three seeds. The gains over EEG-Conformer were 3.88 and 3.31 percentage points, respectively. In a separate internal evaluation, adding EMG distillation to direct word supervision during EEG pretraining raised balanced accuracy by 6.06 and 5.84 points. Distillation brought the student’s pattern of similarities across trials closer to the teacher’s and spread EEG feature variance across more dimensions. In a ten-speaker analysis, masking six frontotemporal electrodes reduced the mean gain more than masking matched sites. We froze encoders from two earlier Mandarin development runs and fitted a linear classifier to each new speaker’s labeled EEG. With all calibration labels, distillation outperformed reconstruction alone by 9.40 points in English and 11.06 in Spanish.

## 1. Introduction

A word label stays the same each time a speaker repeats a word. The muscle activity that produces it varies. Surface electromyography (EMG) records this variation even when a speaker mouths a word silently [1]. Could paired muscle recordings improve word recognition from electroencephalography (EEG) alone? If so, speakers could calibrate and use a decoder without facial electrodes.

Overt speech and silent articulation both involve deliberate speech movements. In silent articulation, the speaker mouths the word without phonation. Imagined speech involves internal rehearsal. Studies of imagined speech have examined grammatical categories [2] and transfer from overt speech [3]. Ahmadi et al. [4] used audio during overt speech and retained auxiliary EMG alongside EEG in their main model for covert commands. Our decoder recognizes spoken and silently articulated words using EEG alone for calibration and inference.

EEG decoders for silent articulation have exploited information from both hemispheres [5] and combined recordings across electrode layouts [6]. A second approach draws on muscle activity during decoding. CAT-Net, for example, combines EEG and EMG at inference to classify Mandarin tones [7]. Here, paired EMG guides the EEG encoder during pretraining.

In knowledge distillation, a teacher can guide a student using privileged information available only during training [8]. PULSE uses additional sensors to train a wearable stress detector [9]. For EEG and EMG, sDREAMER uses self-distillation across sensor pathways for sleep staging [10], while BioX-Bridge transfers intermediate representations from EMG to EEG to detect freezing of gait [11]. Our approach connects work on missing modalities [12] with work on adapting shared EEG models to individuals [13]. Our EMG teacher learns from sound on overt trials and supplies a continuous target for each repetition in both conditions.

What does an EMG teacher add when the EEG student already receives word labels? We vary word supervision and distillation independently, then compare students trained from the same starting point. We examine whether the EEG student and EMG teacher agree on which trials are similar, even among repetitions of the same word. Input gradients and electrode masking reveal how the decoder uses signals from different scalp sites.

Finally, we freeze the Mandarin EEG encoder and fit a linear classifier for each new speaker to test whether the gain carries over to English and Spanish.

## 2. Learning from articulatory EMG

Two EEG students start from identical weights. Both learn to reconstruct masked EEG. One also learns to match the frozen teacher’s representation of each paired EMG trial. Only the EEG encoders carry over to personalization (Fig. 1).

**Figure 1:**
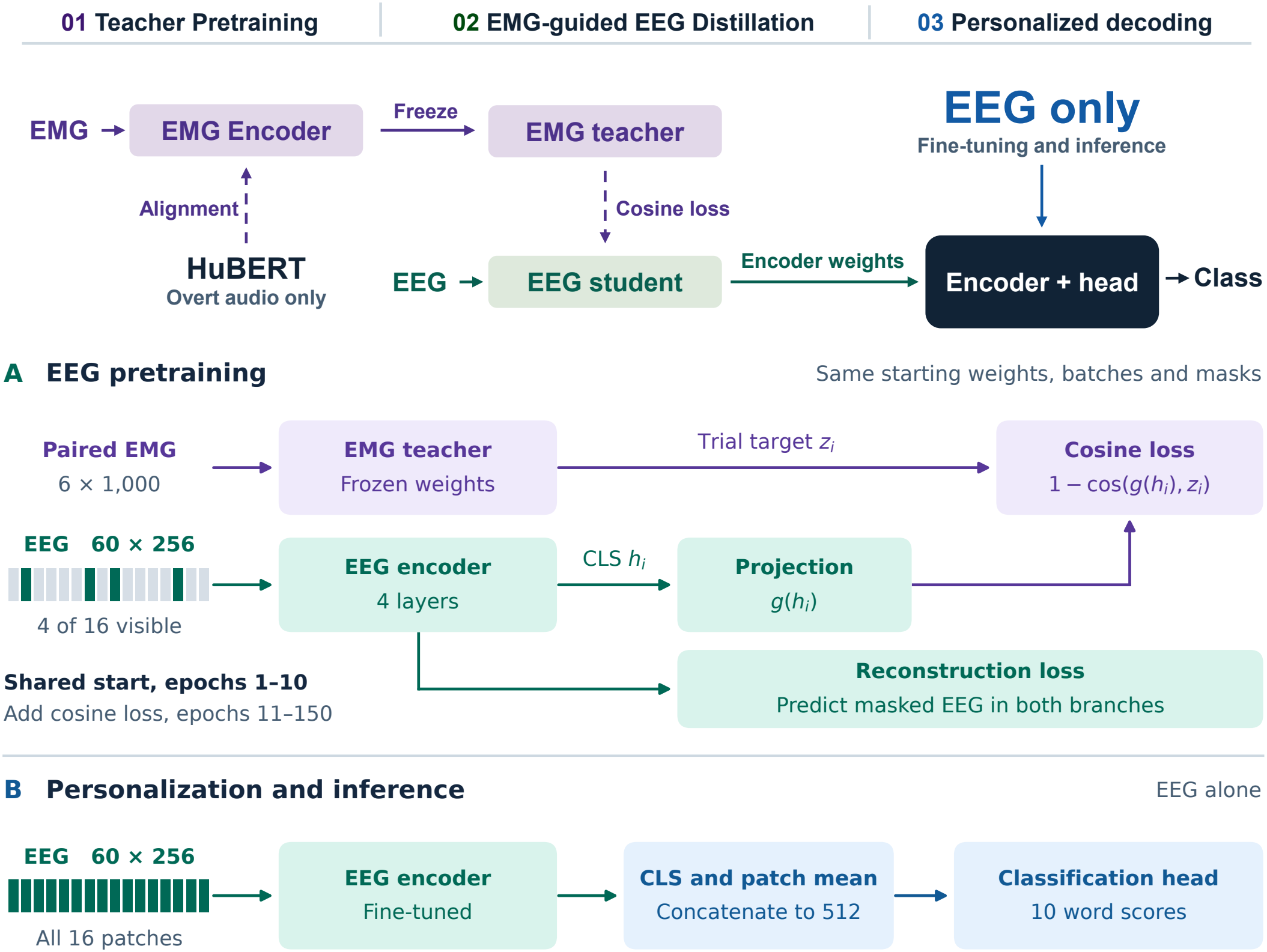
Training and use of the EEG decoder. **Top.** Overt trials provide acoustic targets for the EMG teacher. **Bottom**. (A) The students share ten epochs of EEG reconstruction. From epoch 11, one also matches the projected output *g*(*h*_*i*_) of its classification token (CLS) to the frozen teacher’s output *z*_*i*_ for the same trial. (B) For calibration and inference, the classifier combines the EEG CLS output with the mean of all 16 temporal token outputs.

### 2.1. Training the EMG teacher

For each of six EMG channels, we retained the first 1,000 of 1,001 samples in single precision, applied forward–backward notch filters at 150 and 250 Hz (4 Hz half-width) and standardized the channel within each trial.

The teacher and student share a masked autoencoder design [14] with separate weights. A convolution with kernel size and stride 25 maps the 6 *×* 1000 EMG input to 40 tokens of width 256. A residual block applies a depth-wise convolution across seven tokens, layer normalization and two linear maps (256 → 1024 → 256) separated by a Gaussian error linear unit (GELU). After adding learned positional embeddings, we randomly mask 75% of the tokens and prepend a classification token (CLS) to the ten visible tokens. Each of four Transformer layers has eight attention heads and a feed-forward width of 1,024.

The decoder inserts learned mask tokens, restores temporal order and adds positional embeddings. Two Transformer layers with four heads each and a linear map reconstruct the signal. For both modalities, the reconstruction loss *L*_rec_ averages squared errors over samples and channels at masked positions. A classifier applies dropout (0.5) to the teacher’s CLS output and predicts ten word scores. Its loss *L*_word_ is cross-entropy (CE) with label smoothing of 0.1. Both conditions contribute to reconstruction and classification. Overt trials also contribute an acoustic alignment loss *L*_audio_. The teacher minimizes

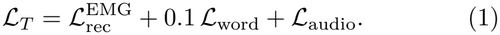

The main experiment used the final layer of HuBERT Base [15] (`facebook/hubert-base-ls960`). All 360 cached targets checked in fold 0 (12 overt training trials per speaker) matched the layer normalization profile of layer 12. We averaged 50 frames of 768 features per trial and projected the mean to 256 dimensions through a 512-unit hidden layer with GELU.

For the *n* overt trials in a batch, let *u*_*i*_ and *v*_*i*_ be the EMG CLS output and projected audio vector for row *i*, each normalized to unit length. At temperature 0.07, the similarities are 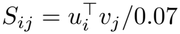. With diagonal targets **d** = (1, …, *n*) and CE averaged over rows, the symmetric information noise-contrastive estimation (InfoNCE) loss [16] is

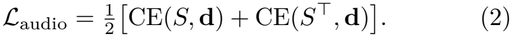

Other overt trials serve as negatives even for the same word. For *n <* 2, we set *L*_audio_ = 0.

### 2.2. Transferring the teacher’s representation to EEG

For pretraining, we subtracted each EEG channel’s temporal mean within each trial and divided by its standard deviation plus 10^−8^. A convolution with kernel size and stride 16 maps each 60 *×* 256 input to 16 tokens of width 256. The local convolution spans seven tokens. It precedes masking, as do the positional embeddings, so visible tokens can carry information from neighboring positions. We randomly mask 12 tokens. The four-layer encoder processes the other four and CLS. After decoding, a transposed convolution, GELU and a temporal convolution refine the reconstruction. Linear interpolation restores the 256 samples.

After ten shared epochs of reconstruction, we copied the model, optimizer, scheduler, sampler and random number states. The students then saw identical batches and masks. For trial *i, h*_*i*_ denotes the EEG CLS output and *z*_*i*_ the frozen teacher’s CLS output on unmasked EMG in evaluation mode. The projection *g* applies two 256-unit linear maps separated by GELU. From epochs 11 to 150, the student loss on a batch *B* was

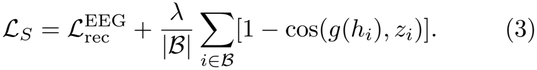

Here cos denotes cosine similarity. The weight *λ* was 1 for distillation and 0 for reconstruction alone. In the five-fold experiment, the students first received word labels during personalization.

Each fold and seed used one teacher and one pair of students, all trained for 150 epochs. The teacher used batches of 64 and an initial learning rate of 5 *×* 10^−4^. After each epoch we measured balanced accuracy (BA), the mean recall across words, on unmasked validation EMG. We froze the earliest checkpoint with the highest BA. The EEG students used batches of eight and an initial rate of 3 *×* 10^−4^. At epoch 150, we retained the encoders and discarded the reconstruction and projection heads.

### 2.3. Personalizing the EEG decoder

For each speaker and condition, we fine-tuned the full encoder and a new classifier on labeled EEG. The encoder received the cached EEG without further standardization or masking. Concatenating CLS with the mean of all 16 temporal token outputs gave 512 features. Layer normalization, dropout (0.1) and a linear map produced ten word scores.

## 3. Experimental design

### 3.1. Participants and trial allocation

In the Tianjin University Multidimensional Speech Patterns Dataset (T-MSPD) [17], 30 speakers read ten visually cued Mandarin words aloud and mouthed them silently in separate blocks. The words included “eat,” “drink,” “left” and “right.” Three pilot speakers contributed more trials than the other 27. EEG and EMG were recorded at 1,000 Hz and audio at 44.1 kHz. Each processed EEG trial had 60 channels and 256 samples.

Within each speaker and condition, we linked EEG, EMG and word labels by processed row index (14,869 overt and 14,851 silent trials). We used the same indices to retrieve cached acoustic targets for overt training trials only.

We formed five folds stratified by speaker, condition and word. Each trial entered the test set once. Reserving 15% of the remainder for stratified validation gave approximately 68% training, 12% validation and 20% test data. Trials from a session could enter different sets. Seeds 42, 2026 and 3407 shared all splits.

Each fold used training trials from all 30 speakers for pretraining and new trials from those speakers for testing. The acoustic indices we checked belonged to the training split. One speaker’s audio had low energy contrast. For another, acoustic patterns often matched the next retained word label, suggesting a systematic offset. Whether any training window contained a held-out utterance remains unresolved.

Sections 5 and 6 report development analyses. Sections 5.3, 5.4 and 6.1 used the same ten speakers from this cohort.

### 3.2. Fitting and model selection

The reconstruction control used the same encoder and training schedule, with *λ* = 0 in Eq. (3). All 900 pairs of fits matched classifier initialization and batch order. EEG-Conformer [18] provided a comparison with a convolutional Transformer trained from scratch for each speaker and condition. Its front end used temporal and spatial convolutions (widths 25 and 60), batch normalization, an exponential linear unit, average pooling (width 75, stride 15), dropout (0.5) and a pointwise projection. Six Transformer blocks used pre-layer normalization, width 40, ten heads, feed-forward width 160 and dropout of 0.5. The classifier mapped flattened features through hidden layers of 256 and 32 units with dropout of 0.5 and 0.3.

Pretraining and personalization used AdamW [19] with weight decay 0.05, gradient norm clipping at 1 and cosine decay toward 10^−6^. In the five-fold experiment, we dropped incomplete batches. For each speaker and condition, all three models trained for 100 epochs with batches of eight and word CE (label smoothing 0.1). Initial rates were 3 *×* 10^−5^ for pretrained encoders and 3 *×* 10^−4^ for new heads and EEG-Conformer.

We tested each of the 2,700 fits once, using the first checkpoint with maximal validation BA.

Archived scores on the same splits extend the comparison to a compact convolutional network, EEGNet [20], and two pretrained EEG models, EEGPT [21] and REVE [22]. EEGNet-8,2 used batches of eight and label smoothing of 0.1. EEGPT and REVE standardized channels within trials and scaled amplitudes by 0.1 and 1, respectively. For REVE, we resampled 256 points to 200 (25/32). Both used AdamW and the earliest checkpoint with maximal validation BA.

### 3.3. Paired comparisons

Averaging unrounded scores over folds and seeds gave one paired difference per speaker and condition in percentage points (pp). We computed 95% percentile confidence intervals (CIs) with 50,000 bootstrap samples of speakers (seed 20261213). Two-sided tests used 200,000 random sign flips (seed 20261214), a plus-one correction and Holm adjustment across four comparisons.

## 4. Word recognition on held-out trials

All 30 speakers improved over reconstruction alone in both conditions (Fig. 2a). Distillation raised mean BA by 18.75 pp for overt speech and 14.63 pp for silent articulation (Table 1).

**Figure 2:**
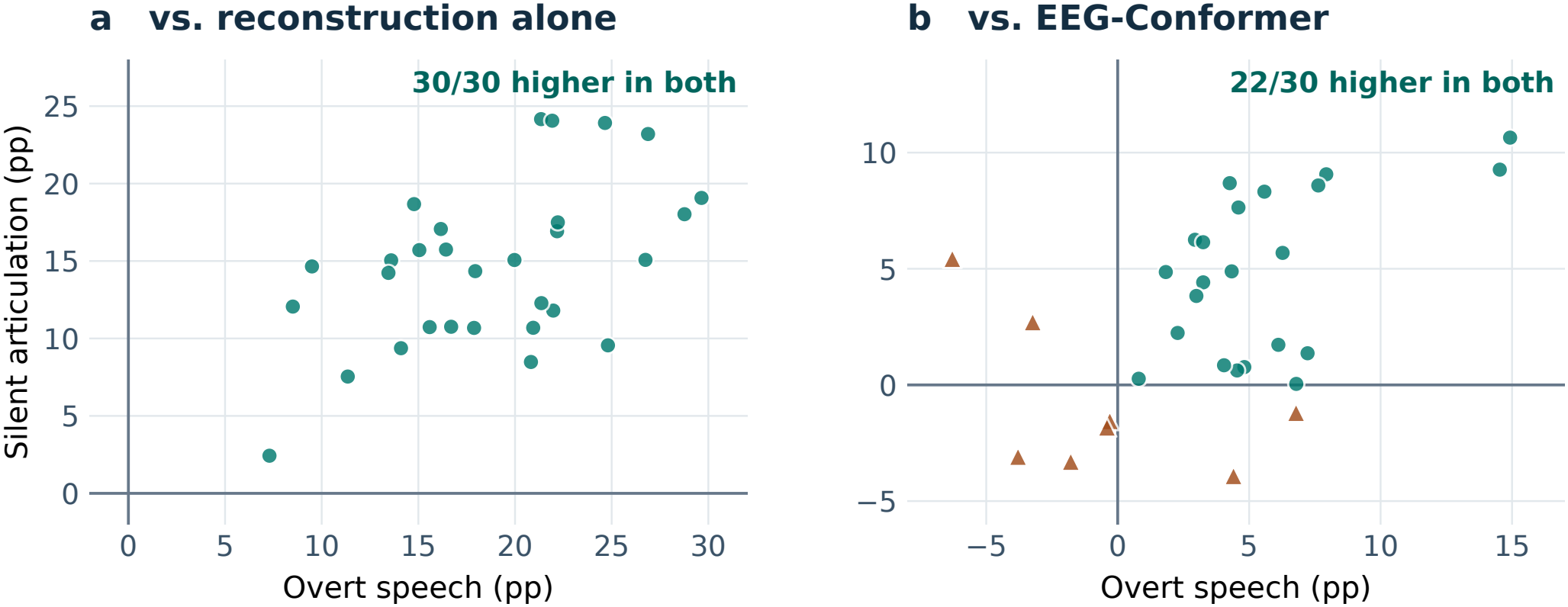
Gains in balanced accuracy for individual speakers. Each point gives one speaker’s mean gain over five folds and three seeds relative to (a) reconstruction alone or (b) EEG-Conformer. The axes show gains in percentage points (pp) for overt speech and silent articulation. Circles mark speakers who improved in both conditions.

**Table 1:** Five-fold testing on held-out T-MSPD trials from the same 30 speakers. (A) Mean balanced accuracy (BA) *±* sample standard deviation across speakers. Bold marks the highest mean in each column. EEGNet, EEGPT and REVE use archived scores. (B) Paired gains from unrounded scores and unadjusted 95% confidence intervals (CIs) in percentage points. Holm correction covers four tests.

| A. Balanced accuracy (%) |  |  |  |  |
| Model | Overt speech | Silent articulation |  |  |
|---|---|---|---|---|
| Reconstruction only | 40.30 ± 15.70 | 30.00 ± 11.58 |  |  |
| EMG distillation (ours) | **59.05** ± 13.80 | **44.63** ± 14.28 |  |  |
| EEG-Conformer | 55.18 ± 12.97 | 41.32 ± 12.63 |  |  |
| EEGNet | 54.53 ± 11.92 | 41.17 ± 10.83 |  |  |
| EEGPT | 34.49 ± 12.69 | 26.13 ± 7.42 |  |  |
| REVE | 47.07 ± 14.20 | 34.28 ± 11.98 |  |  |
| B. EMG distillation minus control |  |  |  |  |
| Control | Condition | Gain | 95% CI | Holm *p* |
| Reconstruction only | Overt | +18.75 | [16.69, 20.80] | 0.00002 |
|  | Silent | +14.63 | [12.80, 16.47] | 0.00002 |
| EEG-Conformer | Overt | +3.88 | [2.28, 5.50] | 0.00022 |
|  | Silent | +3.31 | [1.85, 4.81] | 0.00022 |

Against EEG-Conformer, the mean gains were 3.88 and 3.31 pp, respectively. The distilled decoder led for 24 of 30 speakers in each condition and 22 in both (Fig. 2b). Mean gains over both comparators were positive in every fold and for each of the three seeds.

The mean F1 score across words (macro-F1) also favored distillation over EEG-Conformer for overt speech (58.34% vs. 54.08%) and silent articulation (43.70% vs. 39.96%).

Averaged equally across speakers, recall improved over reconstruction alone for all ten words in each condition. Compared with EEG-Conformer, recall improved for all ten silently articulated words and nine spoken words, falling by 0.76 pp for the remaining spoken word.

## 5. What does the EEG student learn from EMG?

The EMG teacher learns to identify words, but its targets can vary across repetitions. We first test what these targets add to direct word supervision.

### 5.1. Distillation with identical word supervision

A 2 *×* 2 experiment varied word CE and distillation independently (Table 2A). All four students reconstructed EEG for 150 epochs. After ten shared epochs we added CE (weight 0.1), distillation (weight 1), both or neither.

**Table 2:** Development results for two training experiments. Values are mean balanced accuracy (%). (A) All students reconstruct EEG. We vary student word cross-entropy (CE) and distillation. (B) All students receive word labels. We vary teacher word CE and alignment to overt audio. Bold marks the highest mean per condition in each panel.

| A. Internal evaluation (*n* = 30) |  |  |  |  |
| EEG pretraining | Student CE | Distillation | Overt | Silent |
|---|---|---|---|---|
| Reconstruction only | No | No | 34.14 | 26.90 |
| EMG distillation (ours) | No | Yes | 52.25 | **39.27** |
| Word supervision | Yes | No | 46.36 | 33.11 |
| Words and distillation | Yes | Yes | **52.42** | 38.95 |
| B. Earlier validation (*n* = 10) |  |  |  |  |
| EEG pretraining | Teacher CE | Alignment | Overt | Silent |
| No distillation | – | – | 48.57 | 40.80 |
| EMG distillation | No | No | 48.56 | 41.21 |
| EMG distillation | Yes | No | 51.34 | 41.46 |
| EMG distillation | No | Yes | 58.40 | 44.60 |
| EMG distillation | Yes | Yes | **58.51** | **46.88** |

This internal evaluation used only the 20,161 training trials of outer fold 0 (F0) from all 30 speakers. Stratification by speaker, condition and word yielded 15,189 training trials, 1,896 validation trials and 3,076 internal evaluation trials (1,532 overt and 1,544 silent). Seeds 42 and 2026 shared this split. Within each seed, both distilled students used the same teacher selected by validation BA.

All four students then learned from word labels during 100 epochs of fine-tuning with new classifiers and identical batch orders. We selected the earliest checkpoint with maximal validation BA and averaged seeds within speakers. Paired tests followed Section 3.3 with bootstrap seed 231217 and sign-flip seed 231218.

In the primary comparison, both students received word labels during pretraining. Adding the EMG teacher raised BA by 6.06 pp for overt speech (95% CI 3.88 to 8.28) and 5.84 pp for silent articulation (3.67 to 7.91). Both gains remained significant after Holm correction across conditions (*p <* 0.001 each). Of the 30 speakers, 25 improved in each condition and 23 in both. Mean recall across speakers rose for all ten words in each condition.

We also compared the two objectives as separate additions to reconstruction. In this descriptive comparison, mean BA favored distillation over word CE by 5.89 pp for overt speech and 6.15 pp for silent articulation. Adding word CE to distillation changed mean BA by less than half a point in either condition.

### 5.2. How the student represents repeated words

If two trials look similar to the EMG teacher, does the EEG student agree? We examined how this agreement evolved from a common starting point (Fig. 3). At epoch 10, all students shared the same reconstruction model (W) within each seed. From epochs 11 to 150, branches A and B both reconstructed EEG and classified words. Only B matched the EMG teacher. We estimated the contribution of distillation by comparing B with A at epoch 150.

**Figure 3:**
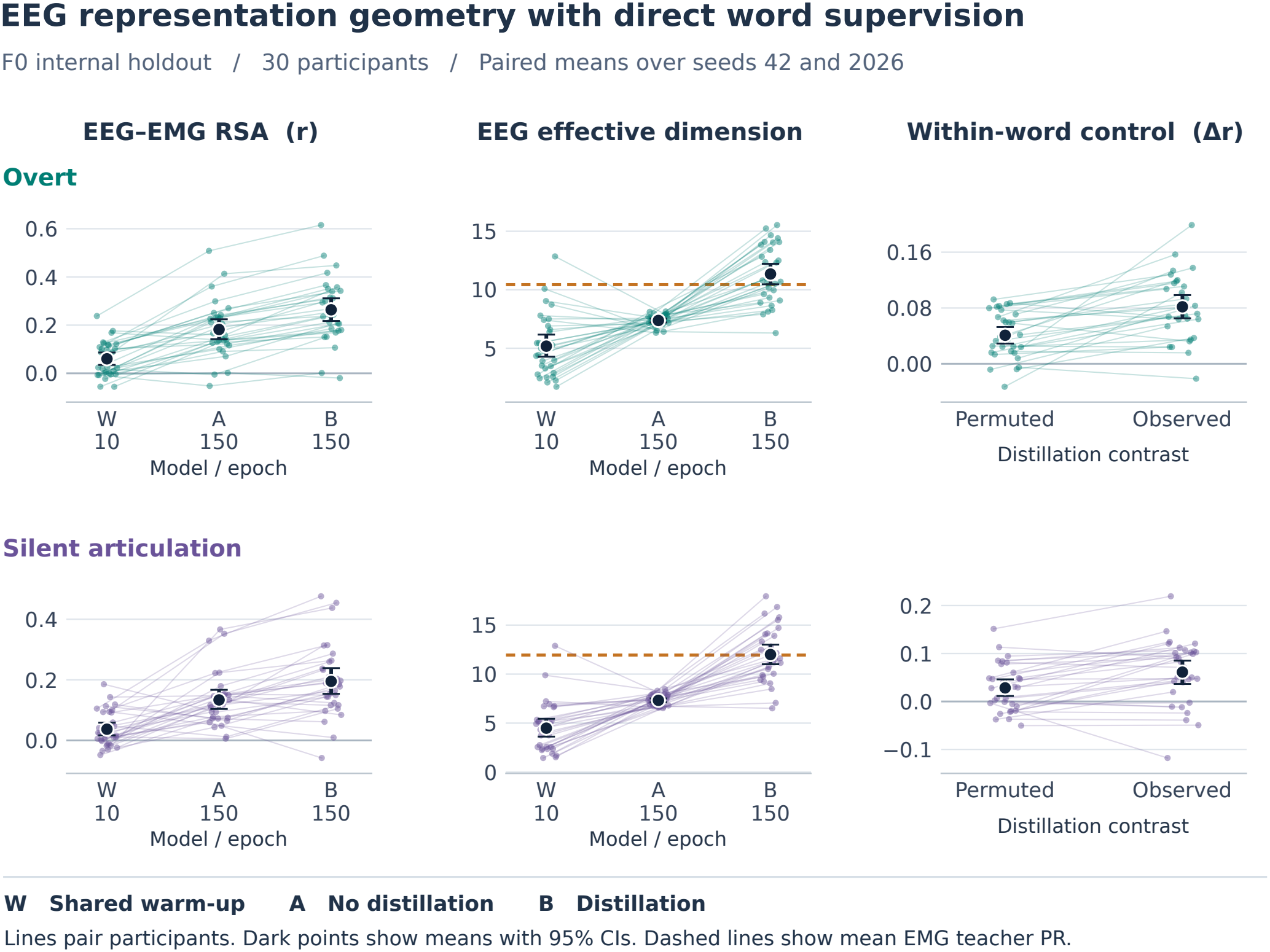
Representation geometry on the internal holdout from fold 0 (F0) in 30 speakers. W is the shared reconstruction model at epoch 10. A and B are parallel branches at epoch 150, both with direct word supervision and only B with EMG distillation. **Left.** Agreement between EEG and EMG trial similarity matrices. **Middle**. EEG effective dimension measured by the participation ratio (PR). Dashed lines mark the teacher’s mean PR. **Right**. The expected difference in agreement (*B* − *A*) after shuffling teacher trials within words and the observed difference. Lines connect measurements from the same speaker. Dark points and bars show means and 95% bootstrap intervals across speakers after averaging the two seeds within each speaker.

For the 3,076 internal evaluation trials, we extracted unmasked 256-dimensional CLS vectors from the teacher, W and all four final students before projection or personalization. For each speaker, condition and seed, we computed the cosine similarity of every pair of trials within each encoder. Representational similarity analysis (RSA) [23] measured agreement as Pearson’s *r* between the upper triangles of the EEG and EMG similarity matrices, excluding the diagonal. We averaged the two seeds within speakers and tested paired differences as in Section 5.1.

#### Agreement with the teacher

Mean agreement rose from W in both branches (Fig. 3, left). At epoch 150, B exceeded A in 29 of 30 speakers for overt speech and 23 of 30 for silent articulation. The mean difference Δ*r* = *r*_*B*_ − *r*_*A*_ was 0.0817 for overt speech (95% CI 0.0652 to 0.0985) and 0.0612 for silent articulation (0.0366 to 0.0851), both with Holm-adjusted *p <* 0.001.

#### Effective dimension

A representation has a higher effective dimension when its variance spreads across more directions. We measured this spread with the participation ratio (PR) [24], 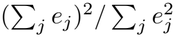. Here *e*_*j*_ are the eigenvalues of the feature covariance. We centered CLS vectors across trials and omitted the unit normalization used for cosine similarity. Both branches increased mean PR from W (Fig. 3, middle). At epoch 150, B exceeded A in 29 of 30 speakers per condition, by 3.97 on average for overt speech (95% CI 3.17 to 4.76) and 4.67 for silent articulation (3.77 to 5.59).

#### Within-word permutation

To separate word identity from variation across repetitions, we permuted teacher trials within each word, speaker and condition after training. We applied the same permutation to rows and columns of the EMG similarity matrix for both students and seeds. Word identity, model weights and predictions stayed fixed.

The mean similarity of distinct EMG trials for each unordered pair of word labels gave the exact expectation under permutation (Fig. 3, right). The observed Δ*r* exceeded this expectation by 0.0408 for overt speech (95% CI 0.0253 to 0.0578) and 0.0329 for silent articulation (0.0154 to 0.0500). Both two-sided tests gave Holm-adjusted *p* = 0.0004 over 4,999 permutations.

#### Students without direct word supervision

In the parallel comparison without student word CE during pretraining, distillation increased agreement in 28 of 30 speakers per condition. Mean Δ*r* was 0.1683 for overt speech (95% CI 0.1259 to 0.2120) and 0.1445 for silent articulation (0.1056 to 0.1859). The original pairings again yielded greater agreement gains than expected under within-word permutation.

### 5.3. Acoustic supervision of the teacher

An earlier ten-speaker validation varied teacher word CE and alignment to overt audio (Table 2B). All students received word labels and began with 30 epochs of reconstruction. Distillation used EMG in both conditions.

We averaged two runs per speaker (fold 0, seed 42 and fold 1, seed 2026) before drawing 50,000 paired bootstrap samples.

With teacher word CE, acoustic alignment raised student BA by 7.16 pp for overt speech (95% CI 3.65 to 10.67) and 5.43 pp for silent articulation (4.08 to 6.87). Adding word CE to an aligned teacher changed BA by +0.11 pp (−1.94 to 2.42) and +2.28 pp (−0.25 to 4.59), respectively.

In a separate comparison, only overt trials supplied auxiliary targets. One student used an acoustically aligned EMG teacher trained without word CE. Two others used audio directly, via a fixed orthogonal projection from QR decomposition or one fitted by singular value decomposition on training data. The EMG-guided student had the highest mean BA for overt speech. For silent articulation, its mean fell below that of the fixed projection and above that of the fitted projection.

### 5.4. Sensitivity to scalp inputs

We used two complementary tests in a ten-speaker development study. Input gradients measured sensitivity to each electrode. Masking tested how much of the decoding gain depended on selected sites. Both tests compared frozen EEG encoders pretrained with distillation or reconstruction alone. We applied layer normalization to each feature vector, scaled it to unit length and fitted a centered ridge classifier (penalty 1) for each speaker and condition.

#### Input attribution

We used an absolute-gradient variant of SmoothGrad [25] (SmoothGrad-Abs). For each trial, we averaged the absolute gradients of the true word’s score with respect to the EEG input over 16 Gaussian perturbations. Noise had a standard deviation of 10% of the sample standard deviation across all channels and time points in that trial. We normalized each map to unit sum, summed over time and averaged trials within each run. Each speaker contributed the mean of two runs, fold 0 with seed 42 and fold 1 with seed 2026.

We examined six frontotemporal electrodes (F7, F8, FT7, FT8, T7 and T8, collectively FT6), the 32 peripheral electrodes including FT6 (OUT32), the other 26 peripheral sites and the 28 inner sites. For each region we summed the attribution shares of its electrodes. Both the attribution and masking analyses used 50,000 bootstrap samples of speakers and two-sided exact paired sign-flip tests. We applied Holm correction separately to eight regional comparisons and four masking comparisons across the two conditions.

Distillation increased the share of attribution at FT6 in all ten speakers in both conditions (Fig. 4a). The mean increase was 4.23 pp for overt speech (95% CI 3.37 to 5.15) and 4.34 pp for silent articulation (3.73 to 4.92), both with adjusted *p* = 0.0156. The other 26 peripheral sites collectively lost attribution share.

**Figure 4:**
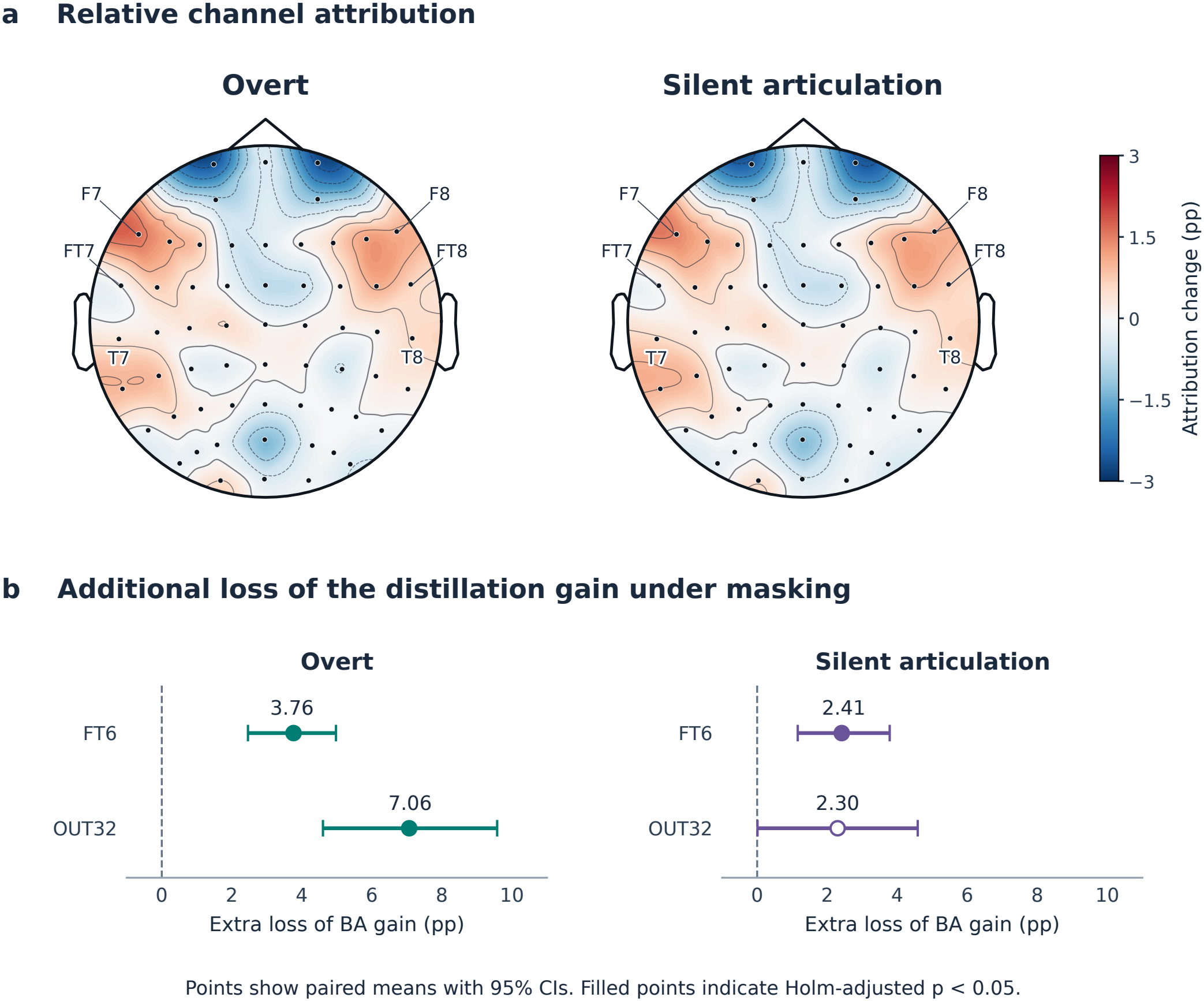
Scalp input attribution and electrode masking in ten speakers. (a) Colors show the change in each electrode’s share of input attribution with distillation relative to reconstruction alone. Both maps use the same scale in percentage points (pp). Dots mark the 60 electrodes. The six labeled sites form the frontotemporal group (FT6). (b) Additional loss of the balanced accuracy gain under each target mask relative to 32 matched masks. OUT32 includes FT6 and 26 other peripheral sites. Points and bars show paired means and unadjusted 95% bootstrap intervals across speakers. Filled points indicate Holm-adjusted *p <* 0.05 across the four masking tests.

The shift toward FT6 persisted when we replaced the fitted weights with five sets of random Gaussian weights scaled to the standard deviation of each fitted classifier. We therefore tested whether masking these electrodes also reduced the decoding advantage of distillation.

#### Electrode masking

We zeroed the same channels during classifier fitting and evaluation. For each speaker, we averaged the scores over both folds crossed with all three source seeds (42, 2026 and 3407). Let *G*(*M* ) denote the BA gain over reconstruction under mask *M* . For a target mask *T* and 32 matched random masks *M*_*j*_, the additional loss of gain is

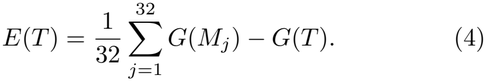

Positive *E*(*T* ) indicates a greater loss under the target mask.

Random masks matched left, right and midline electrode counts and cluster sizes on a four-nearest-neighbor graph of the montage. FT6 controls excluded the target sites. OUT32 controls shared 9–19 sites with the target.

Masking FT6 reduced the gain more than masking matched sites elsewhere in nine of ten speakers per condition (Fig. 4b). The additional loss averaged 3.76 pp for overt speech and 2.41 pp for silent articulation (both adjusted *p* = 0.0117). The distilled encoder retained gains of 9.23 and 4.28 pp, respectively.

Masking OUT32 left gains of 2.55 and 2.02 pp. Relative to matched masks, the additional loss was 7.06 pp for overt speech (adjusted *p* = 0.0078) and 2.30 pp for silent articulation (adjusted *p* = 0.0977).

#### Matching the inputs during pretraining

A separate analysis held the readout mask fixed. We fitted linear classifiers on frozen encoders with 28 channels unmasked. Pretraining used all 60 channels or the same 28.

Matching the mask raised the distilled student’s BA from 14.76% to 25.23% for overt speech and from 13.83% to 20.35% for silent articulation. The gain over reconstruction alone increased by 8.94 pp (95% CI 5.79 to 12.46) and 5.43 pp (2.99 to 8.04), respectively.

## 6. Calibration for new speakers and tasks

### 6.1. Speakers excluded from pretraining

Can a new speaker benefit from other speakers’ muscle recordings? The five-fold test held out trials (Table 1). Here we held out each of five pairs of Mandarin speakers in turn. The other eight supplied EEG and EMG for pretraining, so the donor pools overlapped.

We used a fixed development split (fold 0) and nested subsets of each speaker’s labeled training EEG. At 25%, each speaker supplied 79–100 trials per condition. We fine-tuned all layers, matching the new classifiers’ initial weights and the batch order between students. Each student had 3,943,946 parameters at calibration and EEG-Conformer had 338,570.

EEGNet and EEG-Conformer served as task-specific baselines at each budget. To assess pretraining as a whole, we also trained the student architecture from scratch. This post hoc control matched the learning rates used for personalization, 3 *×* 10^−5^ for the encoder and 3 *×* 10^−4^ for the classifier.

We averaged epoch-100 BA across three seeds per speaker and computed paired bootstrap intervals across the ten equally weighted speakers.

At the prespecified 25% budget, all ten speakers improved over reconstruction alone in both conditions (Table 3). Mean gains were 12.53 pp for overt speech (95% CI 8.66 to 16.01) and 11.38 pp for silent articulation (7.92 to 14.80). Both exact sign-flip tests gave Holm-adjusted *p* = 0.0039.

**Table 3:** New-speaker calibration on T-MSPD. In each of five splits, eight of ten speakers supplied the pretraining data and the other two served as new users. We fine-tuned all layers of both EEG students on 25%, 50% or 100% of each new user’s labeled EEG training trials. Values are mean development balanced accuracy (%) at epoch 100 on a fixed trial split. The from-scratch control uses the student architecture and, in a post hoc analysis, matches its encoder and classifier learning rates. Bold marks the highest mean per column.

|  | Overt speech |  |  | Silent articulation |  |  |
| Model | 25% | 50% | 100% | 25% | 50% | 100% |
|---|---|---|---|---|---|---|
| From scratch (matched rates) | 21.82 | 31.90 | 44.92 | 17.00 | 21.31 | 30.01 |
| EEGNet | 26.62 | 34.65 | 41.39 | 20.19 | 25.44 | 30.54 |
| EEG-Conformer | 33.77 | 44.77 | **55.90** | 25.93 | 31.49 | **40.13** |
| Reconstruction only | 21.93 | 28.58 | 38.18 | 15.36 | 20.48 | 27.46 |
| EMG distillation (ours) | **34.45** | **45.29** | 53.77 | **26.74** | **31.92** | 38.14 |

With all labels, training from scratch outperformed reconstruction alone in both conditions. The distilled student still led this stronger control by 8.85 pp for overt speech (95% CI 4.34 to 13.44) and 8.13 pp for silent articulation (4.25 to 11.97).

The distilled student led EEG-Conformer by less than one point at both smaller budgets. At 25%, the differences were 0.68 pp (95% CI −3.06 to 4.36) and 0.81 pp (−3.44 to 4.95). With all labels, EEG-Conformer led by 2.13 and 1.99 pp, respectively.

#### Calibration with frozen encoders

In a separate analysis, we froze 60-channel EEG encoders pretrained on eight donors (fold 0, seed 42, epoch 150). For each condition, we fitted a ridge classifier to the donors’ EEG features. A second ridge model predicted the difference between each new speaker’s one-hot word labels and the donor classifier’s scores. We added this correction to the donor scores. Both ridge fits used centered data and a penalty of 1 on the squared weights. Calibration subsets matched those in Table 3.

With 25% of the labels, mean BA for overt speech rose from 14.40% with reconstruction alone to 21.42% with distillation (95% CI for the paired gain, 3.29 to 11.06 pp). For silent articulation, mean BA rose from 10.63% to 18.60% (95% CI for the gain, 4.76 to 11.17 pp). The advantage persisted at both larger budgets. With all labels, distillation improved BA over reconstruction alone for nine of ten speakers in overt speech and all ten in silent articulation.

### 6.2. Cross-language transfer with labeled EEG

We next changed both language and vocabulary. For each speaker, we fitted a linear classifier on frozen Mandarin features or fine-tuned the full decoder. Baselines included EEGNet, EEG-Conformer, EEGPT and REVE.

#### Two spoken tasks

Fifteen speakers produced five English commands in a simulated robot task [26]. Calibration used levels 1–6 and evaluation used levels 7–8. We took a one-second window starting 20 ms after the response cue, matched channels by name, interpolated missing sites from four neighbors and resampled to 256 Hz.

Ten speakers produced four Spanish direction words [27]. We evaluated all ten on session 2. Calibration used session 1 for S05 and S10 and session 3 for the other eight. We referenced 128 channels to the EXG1/EXG2 mean, filtered at 0.5–100 Hz and resampled to 512 points. Each target site used four neighbors weighted by inverse squared angular distance (floor 0.35°). For both tasks, the Mandarin encoders received 60 channels with common average referencing and standardized 256-sample windows. For Spanish, we averaged the representations of two consecutive windows before classification.

#### Encoders and classifiers

The source encoders came from two earlier Mandarin development runs per student (fold 0, seed 42 and fold 1, seed 2026). For each frozen encoder, we applied layer normalization to each feature vector and scaled it to unit length. We centered the calibration features and one-hot targets. Each ridge fit minimized the sum of squared errors with a penalty of 1 on the squared weights. The intercept was unpenalized.

We fitted the classifiers separately and averaged BA over the two fits per speaker and student. Controls used features from EEGPT, REVE or a randomly initialized encoder. The random control used two initializations, each with a fitted ridge classifier.

In the trainable setting, we fine-tuned each student with a new classifier. Initial learning rates for the student encoder and classifier were 3 *×* 10^−6^ and 10^−4^ in English and 3 *×* 10^−5^ and 3 *×* 10^−4^ in Spanish. The random control learned both the encoder and classifier from scratch.

We shuffled trials each epoch and used batches of eight. We kept smaller batches and merged a final singleton into the preceding batch. With one example per class, each epoch comprised a single batch of five English trials or four Spanish trials. We averaged epoch-100 BA over three target seeds (42, 2026 and 3407) for each model, then over the two source encoders for each student.

#### Calibration labels

For each speaker and class, we shuffled calibration trials ten times. The first one, three or five trials in each ordering gave nested subsets shared across methods. The full calibration set comprised 147–150 trials per English speaker and 20–40 per Spanish speaker. We used that set once per model and seed, outside the ten draws. For three Spanish speakers, five trials per class already exhausted the calibration set.

We averaged draws within speakers and weighted speakers equally. For each language, setting and budget, we computed a 95% CI for the paired gain over reconstruction alone using 50,000 bootstrap samples of speakers (seed 20261215).

#### Transfer with fixed features

With all labels, the distilled encoder had the highest mean BA in both languages among the frozen models in Table 4A. It improved on reconstruction alone for 14 of 15 speakers in English and eight of ten in Spanish. The mean advantage was already visible with one example per class and grew with each larger budget (Table 4B).

**Table 4:** Cross-language transfer with labeled EEG from each target speaker. English has 15 speakers and five commands. Spanish has ten speakers and four direction words. Frozen encoders use speaker-specific ridge classifiers. In the trainable setting, both students undergo full fine-tuning. (A) Mean development balanced accuracy (%) with all calibration labels. Bold marks the highest mean among the models shown in each column. For EEGNet and EEG-Conformer, we report only the trainable setting. (B) Paired gains over reconstruction alone in percentage points with 95% bootstrap intervals across speakers.

|  | Frozen encoder |  | Trainable encoder |  |
|  | English | Spanish | English | Spanish |
|---|---|---|---|---|
| A. All calibration labels, balanced accuracy (%) |  |  |  |  |
| Random initialization | 26.10 | 25.79 | 26.81 | 35.12 |
| EEGNet | – | – | 41.10 | 33.52 |
| EEG-Conformer | – | – | **45.20** | 36.81 |
| EEGPT | 31.76 | 34.58 | 29.21 | 33.57 |
| REVE | 28.30 | 31.81 | 29.05 | 38.12 |
| Reconstruction only | 28.28 | 30.14 | 33.04 | 42.50 |
| EMG distillation (ours) | **37.68** | **41.19** | 41.77 | **44.45** |
| B. Gain from EMG distillation by calibration budget (pp) |  |  |  |  |
| 1 trial per class | +2.13 [0.77, 3.57] | +2.75 [0.32, 5.81] | +1.90 [0.70, 3.14] | +1.04 [−0.21, 2.35] |
| 3 trials per class | +4.78 [2.76, 6.84] | +5.55 [1.69, 10.56] | +3.29 [1.58, 5.00] | +2.61 [1.12, 4.44] |
| 5 trials per class | +6.26 [3.92, 8.67] | +7.08 [2.38, 12.43] | +4.55 [2.69, 6.34] | +1.77 [−1.59, 4.68] |
| All labels | +9.40 [5.64, 13.53] | +11.06 [4.97, 18.38] | +8.73 [5.02, 13.08] | +1.95 [−2.47, 6.28] |
| Speakers improved vs. reconstruction (all labels) | 14/15 | 8/10 | 14/15 | 7/10 |

#### Transfer with fine-tuning

With all labels, EEG-Conformer led the trainable models in Table 4A for English and the distilled student led for Spanish. The gain over reconstruction alone was 8.73 pp in English. In Spanish, the gap narrowed from 11.06 pp with frozen encoders to 1.95 pp with fine-tuning. At smaller budgets, the Spanish gain peaked at three examples per class (Table 4B).

## Discussion

All 30 speakers benefited from distillation over reconstruction alone in the five-fold test. The internal evaluation revealed an asymmetry. The teacher improved recognition even with direct word supervision during EEG pretraining. Direct word supervision added little to the distilled student’s mean accuracy. A word label groups repetitions together. The EMG teacher can give each repetition a different target.

### Acoustic supervision

A single EMG encoder served both conditions. In the earlier ten-speaker validation, aligning it with audio from overt trials improved recognition of both spoken and silently articulated words. In the five-fold study, all speakers shared a teacher within each fold and seed. Uncertainty about the original audio events therefore extends to the teacher’s supervision of both conditions.

### Representation geometry

Word supervision alone brought the student’s trial similarities closer to the teacher’s. Distillation further increased agreement at the same training epoch (Fig. 3). The distilled encoder distributed variance across more directions and preserved more of the teacher’s similarity structure among repetitions of a word. These differences were already present before personalization.

Across speakers, the increase in agreement correlated weakly with the gain in BA (Spearman *ρ* = 0.092 for overt speech and −0.133 for silent articulation, *p* = 0.628 and 0.484 from 49,999 permutations). The within-word shuffle tests the geometry of trained representations. Changing the pairs during pretraining would test whether matching repetitions improves recognition.

### Sensitivity to scalp inputs

The frontotemporal shift in attribution persisted with random classifier weights. This pattern reflects input sensitivity even in the absence of a learned word classifier. With fitted classifiers, masking these six sites cost more of the gain than masking matched sites elsewhere. The remaining electrodes still supported a gain in both conditions (Fig. 4). Training with the same 28 channels available at readout recovered much of the loss under the larger mask. These changes describe the decoder’s sensitivity to scalp signals, which can include facial muscle activity during deliberate articulation [28].

### What transfers across languages

A linear classifier trained on each new speaker’s EEG retained the advantage of distillation across two new vocabularies, even with the Mandarin encoder frozen. In Spanish, fine-tuning helped the reconstruction-only student close much of the gap.

### Calibration and scope

For new Mandarin speakers, the distilled decoder and EEG-Conformer had similar means at the smaller budgets. With all labels, the distilled decoder outperformed its counterpart trained from scratch. EEG-Conformer had the highest mean at the full calibration budget in this ten-speaker study.

All three tasks used each speaker’s labeled EEG to recognize isolated words or commands.

## 8. Conclusion

Articulatory EMG improved EEG word recognition even when the student received direct word supervision during pretraining. Distillation brought the student’s pattern of similarities across trials closer to the teacher’s. The advantage over reconstruction persisted in English and Spanish with the Mandarin encoder frozen. New speakers could calibrate and use the decoder with EEG alone.

## Ethics of the original recordings

The T-MSPD investigators report informed consent, including written guardian consent for minors, and approval by the Ethics Committee of Tianjin University (TJUE-2024-378) [17].

## Data availability

T-MSPD is available by application through Science Data Bank (CSTR 31253.11.sciencedb.24416) [17]. Zenodo hosts the English data (record 14645653, version 1) [26]. The Spanish data are on OpenNeuro (ds003626) [27].

## Declaration of generative AI and AI-assisted technologies in the manuscript preparation process

OpenAI’s ChatGPT assisted with drafting and editing the text, preparing analysis scripts and checking reported values against archived results. The overview in Fig. 1 uses existing vector elements from the authors’ diagram. We used scripts to draw the model schematic and to plot the numerical results in Figs. 2–4. The authors are responsible for the manuscript and its interpretation.

